# Highly informative gene embeddings via reference-aware encoding and self-supervised learning: training RAVENs

**DOI:** 10.64898/2026.12.03.771065

**Authors:** Louis Fabrice Tshimanga, Valerio Nucera, Riccardo Fratti, Mikele Milia, Federico Del Pup, Andrea Zanola, Barbara Di Camillo, Henning Müller, Manfredo Atzori

**Affiliations:** Padua Neuroscience Center, Padua, 35128, Italy; Department of Neuroscience, University of Padua, Padua, 35128, Italy; Department of Information Engineering, University of Padua, Padua, 35128, Italy; Information Systems Institute, University of Applied Sciences Western Switzerland (HES-SO Valais), 3960 Sierre; Université de Genève

## Abstract

We present **R**eference-**A**ware **V**ariant **E**mbedding **N**etworks (RAVENs). Human genomes share a 3 billion base-pairs reference template punctuated by an average of 5-7 million individual variations, primarily comprising single nucleotide polymorphisms (SNPs) and insertion or deletions. Due to redundancies in the genetic code, non-coding regulatory function and unknown roles, it is extremely difficult to map how these sequence-level variations propagate across genomic, transcriptomic, and proteomic strata to dictate phenotype. Directly correlating millions of high-dimensional features with specific outcomes has severe computational bottlenecks; traditional Genome-Wide Association Studies (GWAS) are constrained by multiple-testing burdens to yield candidate sources. While deep learning can capture complex non-linear interactions, standard sequence models face severe scaling trade-offs between quadratic attention mechanisms and inefficient long-context recurrence when processing long stretches of DNA, in the absence of a priori filtering heuristics. In this study we focus on efficiently representing all SNPs that differentiate a subject’s gene from its reference. The final representation must entail known phenotypical differences due to sequence differences, and possibly uncover new relationships between genotype and phenotype. We first develop **P**ositional-CDF, **L**ocus-frame, **U**nit-base, and **M**utation-type **E**ncoding (PLUME), a deterministic, lossless encoding of genetic differences from a reference. We then train RAVEN models to process and compress PLUME tokens with **S**elf-supervised **E**mbedding of **ED**its (SEED), obtaining a rich latent space of Single Nucleotide Variants through predictive and autoencoding objectives. The informativeness of RAVEN embeddings is validated on human, animal and bacterial genetic data via classification tasks and visualizations. PLUME and RAVEN allow for reductions up to *×* 600 and *×*8.0 *−* 14, 258 in feature width, compared to full-sequence and Variant Call Files, respectively. Our results show that sequences projected in SEED-induced vector spaces are clustered by genes and ancestry, with directions that encode the number, position, and contents of mutations. Aggregating gene representations for each individual, we obtain biometric fingerprints, clustered by interpretable external features. Across experiments with data of several species, separate regions of the embedding spaces are associated with phenotype and clinical differences. PLUME and SEED are naturally extended to Insertion-Deletion mutations, non-coding RNA and amino-acid sequences. The computational compactness of RAVENs may foster a democratization of transfer learning, fine-tuning and total pretraining of models tailored to application domain, as well as lowering the costs of scaling foundation models.

## 1 Introduction

Genomes within a species are distinct, but the high degree of sequence conservation allows for the definition of a standard reference genome. Aligning individual sequences against this reference reveals a shared structural template punctuated by a well characterized catalog of genetic variants. In humans, the reference genome spans approximately 3 billion base pairs, with any single individual carrying on average between 4.9 and 6 million Single Nucleotide Variants and Polymorphisms (SNVs, SNPs) and 1 million short (≤ 50bp) insertions (INS) and deletions (DEL) [1]-[2]. From an information-theoretic perspective, the genome operates as a discrete digital encoding system for RNA and protein machinery. Therefore, even homologous proteins across subjects and species can be viewed in light of their edit-distance to an appropriate reference. These facts suggest a path towards highly compressed yet informative representations of genetic variations, and a virtuous interaction with automated information processing and deep learning. DNA nucleotide bases embody 4 distinct symbols; RNA bases embody an equivalent set of 4 symbols. The genetic code translates each of the 64 possible triplets of symbols into one of 22 actions (20 specific “add amino acid” actions, one of which also means “start”, and “stop”); it is deterministic and partially redundant. Therefore, nucleotide substitutions within coding regions may either alter the downstream amino acid sequence or remain synonymous, depending on their context. Meanwhile, variations within non-coding regions may alter the regulatory syntax that governs gene expression and molecular signaling. Collectively, these sequence-level variations drive phenotypic diversity across both healthy and pathological spectra, and accumulate through lineages. It is still a formidable computational challenge to model functional consequences of these variants and map complex phenotypes back to their precise genetic etiology, due to the non-linear interactions across the genomic, transcriptomic, and proteomic strata, and the unfavorable ratio of possible features per individual. Traditional methodologies, such as Genome-Wide Association Studies (GWAS), attempt to map these relationships by testing individual SNPs for statistical association with specific traits. However, GWAS are fundamentally constrained by the severe multiple-testing burden relative to available cohort sample sizes. Furthermore, it typically uncovers statistical candidates or loci in linkage disequilibrium rather than elucidating explicit, causal biological mechanisms. While deep learning architectures are theoretically capable of capturing the non-linear interactions that traditional statistical methods miss, standard sequence models face major scaling limitations. The quadratic computational and memory complexity relative to sequence length, characteristic of conventional attention mechanisms, makes processing of long genomic intervals computationally prohibitive: hardware-aware implementations enhance throughput and use less memory, but do not always apply. Fully recurrent approaches tend instead to be much less effective, and harder to train for long contexts. Consequently, successful architectures tend to be hybrid or implement sequence compression at the tokenization level, and downsampling strategies. In particular, full Transformers usually tokenize biological sequences into *k*-mers sequences (typically, 6 nucleobase per token), while Convolutional approaches heavily downsample sequences. Both approaches lose single nucleotide resolution while aiming at modeling long-range dependencies. Crucially, models learn what to compress and how to downsample in an end-to-end, data-driven manner, since it is a priori unknown which variations may be critical to downstream predictions. In this study we overcome these computational hurdles in three steps. First, we present **P**ositional-CDF, **L**ocus-frame, **U**nit-base, and **M**utation-type **E**ncoding (PLUME), an efficient and reference-dependent encoding of genetic variations that is mathematically lossless (up to numerical precision). Second, we introduce **R**eference-**A**ware **V**ariant **E**mbedding **N**etwork (RAVEN), a relatively small Transformer-like model justified by the relevant properties of our data and the desired features of our outputs. Third, we train RAVEN with 2 self-supervised learning objectives, respectively predictive and autoencoding **S**elf-supervised **E**mbedding of **ED**its (predSEED and autoSEED). The output embeddings are devised to retain as much biologically relevant information as possible, taking advantage of high-dimensional vector spaces, without ever using labels. A trained RAVEN is readily applicable to unseen samples. While we focus on embedding subjects’ genes based on their SNPs, the techniques are described in their natural extensions to insertion and deletions, as well as sequences of amino acids. Notably, our deterministic encoding scheme lends itself to the synthesis of data that depend only on the genetic reference of choice, allowing data augmentation and synthetic pretraining at scale. We evaluate our methodology on a small collection of SNPs datasets in different organisms (bacteria, dogs, humans), showing the generalizability of these techniques upstream of lineage clustering, phenotype classification and disease prediction, with potential returns in causal explainability at the SNP level. For each of the considered species and tasks, the obtained gene embeddings demonstrate the capability to compress genetic information up to 19.8-fold without PCA, while preserving the informativeness of the representation, not only reducing computational effort but also potentially improving sample efficiency in downstream analyses. The algorithms behind PLUME and SEED have been filed for patent.

**Figure 1:**
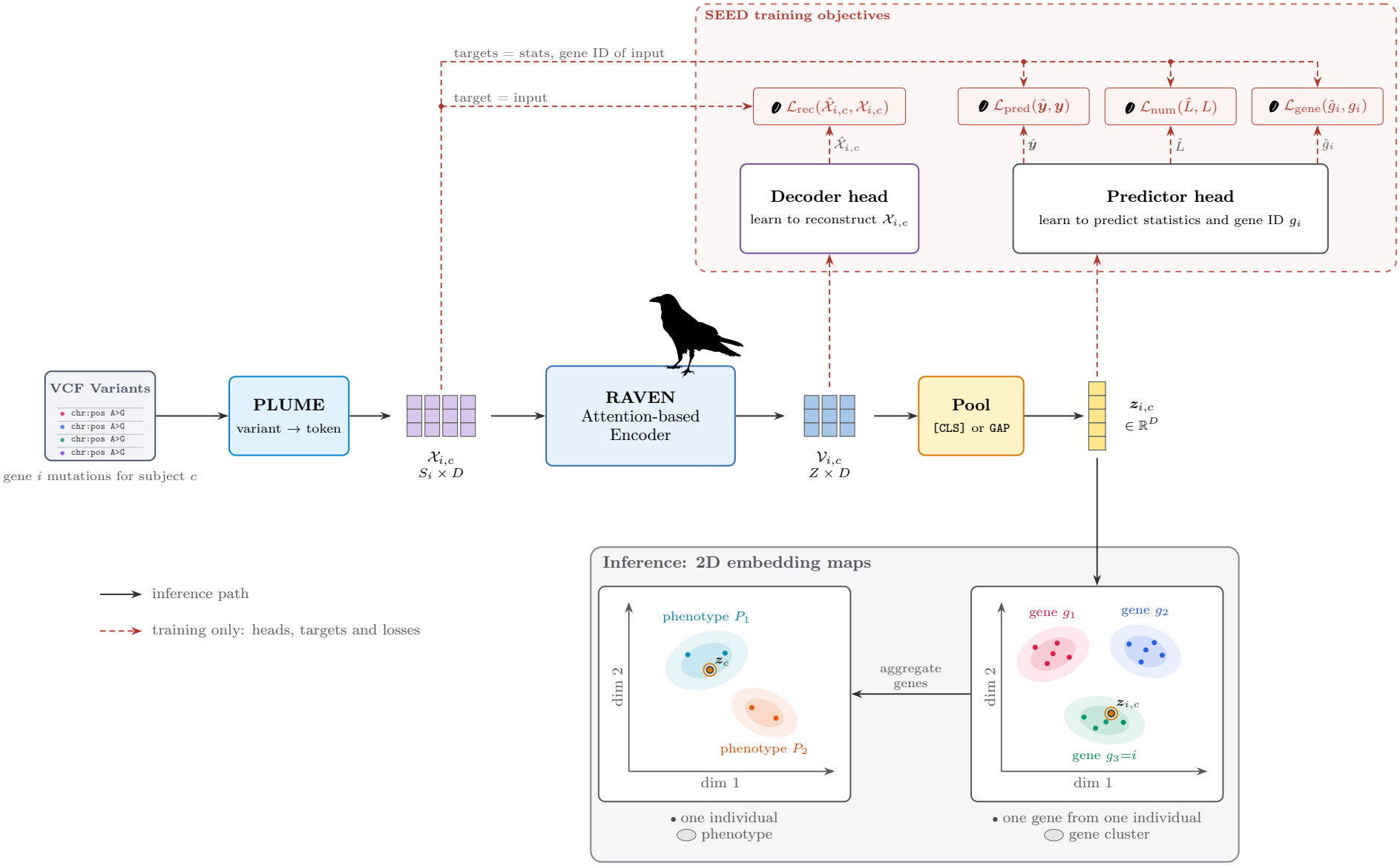
Trained RAVEN forward scheme: the set of variants from a cohort is embedded into an informative vector space of individual genes, then aggregated by individual subjects. Data compression at maintained biological informativeness is achieved by self-supervised training.

### 1.1 Related Works

RAVEN can characterize cohort genotypes. Relevant methods in the literature comprise: popvae[3], a Variational Autoencoder that learns distributions of latent codes to reconstruct a complete VCF subject array; Diet Networks[4], hypernetworks where a programmer neural network learns how to embed SNPs features in a compact way based on their distribution in a cohort. Both networks can select for DNA sections only at training time, while RAVENs could be trained on whole genomes and then deployed only for specific genes at test-time. For an in-depth view of deep learning methods in population genetics, the reader is directed to [5]. Gene variation is involved in regulatory networks of gene expression and transcription, affecting cell physiology, development, and phenotype. Historically, convolutional approach have dominated nucleotide sequence readings for chromatin level prediction. DeepSEA [6] is a Convolutional Neural Network (CNN) that performs sequence-to-expression prediction, based on chromatin features (919 features on DNase, Transcription Factor binding, histone marks), originally limited to 1 kbp windows of DNA. Basenji [7] is an influential CNN that directly predicts expression counts (DNase-seq, ChIP-seq, CAGE). CLIPNET ([8][9]) is another CNN for sequence-to-function prediction working at SNP resolution, trained with a profile reconstruction head, and a mutation count head, similarly to autoSEED and predSEED, then fine-tuned to predict transcription. In [10], the authors employ Enformer, a hybrid CNN-Transformer model. All such models do not focus on the embedding representation, but rather on the prediction task on top of it; they tackle the length of input data by massive downsampling and thus receptive field enlargement in deeper layers; sequences are fully encoded, using one-hot-encoding, making inputs very large in spatial size and short in feature size, or SNP encoded with sums of allele one-hot-encodings (CLIPNET); they do not track how each input refers to a variable-sized set of mutations, on variable locations, and they hard code spatial processing bias into convolutions. Pre-trained genomic language models aim at being foundation models, i. e. yielding task-independent representations with strong genaralized performance on downstream tasks, using sequence architectures such as Transformer bi-directional encoders and State Space Models (SSMs) trained on masked language modeling (MLM)[11] or auto-regressive prediction[12]. DNABERT[13] adapts bidirectional transformer encoders to *k*-mer tokens (6 bp as a standard), trained by MLM, with DNABERT-2[14] resorting to dataset statistics for tokenization, via Byte Pair Encoding (repeatedly merging the most frequent neighboring bytes into a new token). Evo-2[15] is one of the latest models employing auto-regressive pretraining on a hybrid Transformer and SSM architecture (“striped” HyenaDNA[16]) that processes DNA sequences at single nucleotide resolution, from several species in all domains of life. These models are typically very large, with bi-directional encoders usually processing limited windows, and SSMs degrading with context length surpassing training. Evo-2 models range from 7 to 40 billion parameters and are trained on multiple GPUs, often requiring multiple devices also at inference time, hindering widespread use on novel and private data. RAVEN is unique in its variant-only tokenization that otherwise maintains single nucleotide resolution, in its positional encoding algorithm that maintains reference-awareness of location, and its compact architecture that naturally lends itself to hierachical representations at the gene, chromosome, and individual level. SEED is unique in how our token encoding shapes the loss objective both in predSEED and autoSEED, and its use of compression for autoencoding instead of MLM. Considering general and abstract deep learning architecture, DeepSets[17] is a foundational work characterizing the classification, representation, clustering, and anomaly detection of sets, specifying the needs for permutation invariance or equivariance. Set Transformer[18] introduces cross-attention blocks as set pooling and set decoding blocks, relevant to computational complexity reduction, RAVEN encoding and autoSEED reconstruction objective.

## 2 Materials and Methods

Our proposed method consists of 2 different stages:

- a deterministic and lossless encoding of genetic variants into vector form
- a learnt function to aggregate a collection of variant-level vectors into a single fixed-dimensional gene embedding.

The encoding scheme is defined to preserve all the information contained in the original variant representation, whereas RAVEN is the aggregation function learned through self-supervised training and performing lossy compression. Specifically, RAVEN is trained using predictive and reconstruction objectives (predSEED, autoSEED) designed to meaningfully retain or discard the information encoded in the input variants. The resulting embedding provides a compact representation of the original genetic variation profile. It can be used for exploratory analyses and visualization aimed at identifying biologically meaningful patterns in cohorts, as well as input to downstream machine-learning tasks of biomedical relevance.

### 2.1 Datasets

We evaluate the method on three cohorts that span organisms of different genome size, ploidy and population structure, and phenotypes of different genetic architecture. Table 1 summarizes them. The human cohort comes from the Answer ALS resource [19] and holds 939 subjects, 841 diagnosed with amyotrophic lateral sclerosis (ALS) and 98 neurologically healthy controls, an imbalance of 8.6:1. Variant calls cover a panel of 55 genes with established or candidate involvement in ALS, among them *SOD1*, *TARDBP*, *FUS*, *C9orf72*, *NEK1*, *KIF5A*, *UNC13A*, *OPTN* and *TBK1*. The panel is entirely autosomal and the phenotype is polygenic with a small control group, making this cohort the most adversarial of the three to be studied.

**Table 1:**
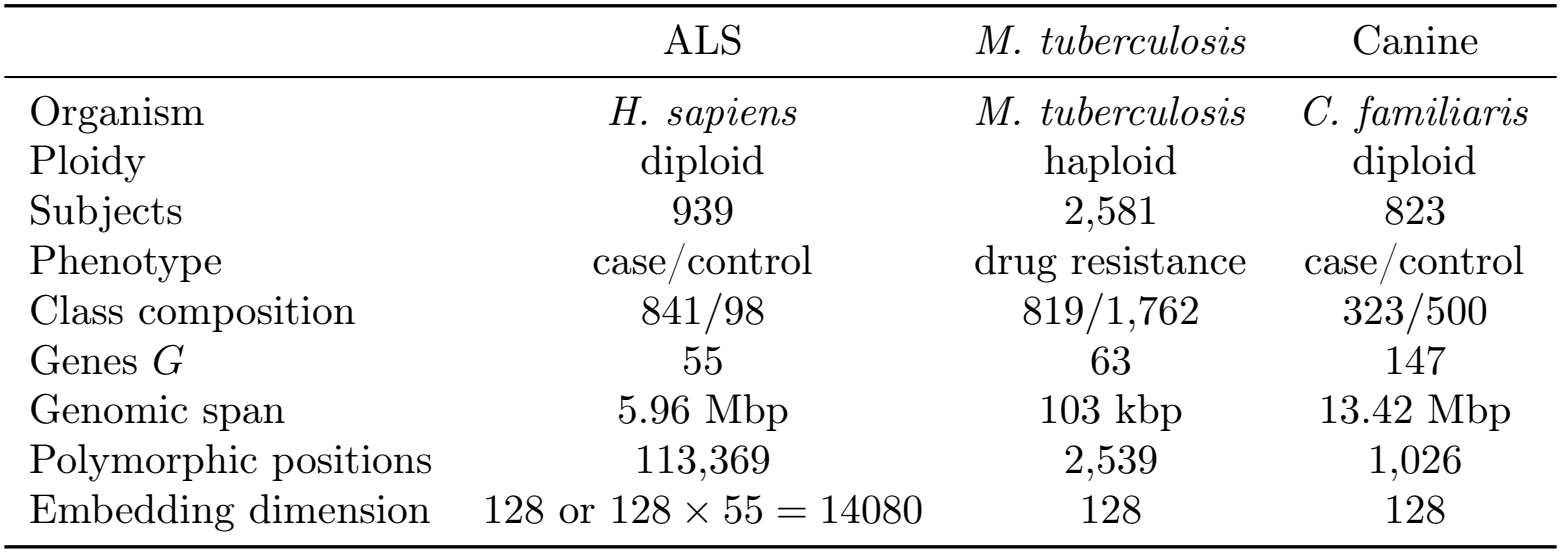
The three cohorts. Polymorphic positions are those retained after filtering, pooled over subjects. The genomic span counts the distinct reference bases a panel covers, with overlapping loci counted once.

|  | ALS | *M. tuberculosis* | Canine |
|---|---|---|---|
| Organism | *H. sapiens* | *M. tuberculosis* | *C. familiaris* |
| Ploidy | diploid | haploid | diploid |
| Subjects | 939 | 2,581 | 823 |
| Phenotype | case/control | drug resistance | case/control |
| Class composition | 841/98 | 819/1,762 | 323/500 |
| Genes *G* | 55 | 63 | 147 |
| Genomic span | 5.96 Mbp | 103 kbp | 13.42 Mbp |
| Polymorphic positions | 113,369 | 2,539 | 1,026 |
| Embedding dimension | 128 or 128 × 55 = 14080 | 128 | 128 |

The bacterial cohort holds 2,581 clinical isolates of *Mycobacterium tuberculosis*, characterized over 63 genes of the H37Rv reference and annotated for drug (isoniazid) resistance, 1,762 susceptible and 819 resistant, assembled from the collection distributed with PowerBacGWAS [20]. Resistance in this haploid species approaches a monogenic trait, carried by a small set of known resistance-conferring mutations. The isolates also carry a phylogenetic lineage annotation, that can be used to characterize population structure.

The canine cohort comes from the Cornell canine genotyping resource [21], holding 1,510 dogs. We retain the 823 carrying a categorical phenotype annotation tied to named breeds, and discard continuous measurements together with annotations spread over many unnamed breeds. The retained dogs fall into five breed groups, characterized over 147 autosomal genes. Each dog carries an annotation for one of five conditions: epilepsy, granulomatous colitis (GC), lymphoma, mast cell tumour (MCT) and portosystemic vascular anomaly (PSVA). Each condition was ascertained within one breed group, which covers one or more closely related breeds. Only dogs of that group are informative for it, and contrasting a condition against all other dogs would measure breed. We therefore perform 3 tiers of classification: group-breed classification, case/control per diagnosis restricted to each group, and then manifest case vs non-manifest, i.e. calling a dog a manifest case when the condition of its group affects it. The latter classification is not a proper diagnostic labeling, however having both cases and controls for every breed group and disease allows the prediction to be non-trivial. Case proportions differ across groups, so breed stays weakly predictive of the pooled variable, and we quantify that dependence with the results. This gives 323 cases and 500 controls.

### 2.2 Data format

The central observation underlying our work is that homologous sequences collected from individuals within a population can be aligned to derive a population-level reference, usually defined by the most frequent nucleotide at each position. Each individual can then be characterized by the set of differences between its sequence and such reference. Namely, any variant detected with short read sequencing can be described either as a subsequence replacing the reference subsequence (SNP), an added subsequence inserted between parts of the reference (insertion, INS), or the missing of a reference subsequence (deletion, DEL). This information is stored in Variant Call Format (VCF) files, downstream of several heuristics for the evaluation of alignment, reference and variants, and confidence of calls. However, as long as data are uniformly preprocessed upstream of our pipeline, these techniques do not affect our choices. The input of the pipeline hereby proposed can be viewed as a data frame. A data row is a collection of drifts from the reference, per individual genome, or genome partitions (we partition in genes). Thus we represent all variants (VAR) of a subject’s gene as a list containing: the gene ID, a sublist of VAR positions, and a sublist of VAR alternates. The features of a variant token must then illustrate:

- the starting position of the drift from the reference sequence (position, possibly in the relative frame of reference of the gene)
- the type of drift (SNP in the following experiments, also INS and DEL in general)
- the content of the drift (the nucleotide of a SNP in the following experiments, or the nucleotide(s) of an INS in general).

Such features are expressed in vector form.

Since our experiments focus on SNPs, we hereby access only such a row of the tabular form, accumulating SNPs over all records of a subject *c* on a gene *i*:

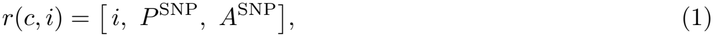

but the complete row is:

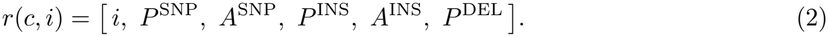

Here *i* indexes the gene in the set G under study, the same index that labels the gene in the encoding of Section 2.3. The five remaining entries are lists, each possibly empty, holding the variants carried by the sample *c* on the *i*-th gene. *P* ^SNP^ list holds the gene-relative positions of the SNPs and *A*^SNP^ list holds their alternate bases in the same order, so the *n*-th entry of *A*^SNP^ is the base now found at the *n*-th position of *P* ^SNP^. *P* ^INS^ holds the positions of the INS and *A*^INS^ their inserted bases, paired the same way. *P* ^DEL^ holds the positions of the DEL. SNP and INS entries satisfy |*P* ^SNP^| = |*A*^SNP^| and |*P* ^INS^| = |*A*^INS^|. DEL carry positions of all deleted basesand no alternate base, since a lost base leaves nothing to record.

A genotype carrying two distinct alternate alleles, such as 1/2, splits into two rows. Both keep the same position and each carries its own alternate allele, and the model receives them separately.

### 2.3 Data encoding: PLUME

Data are encoded in a *D*-dimensional vector space, R*^D^* with our PLUME algorithm. *D* can be considered the first hyperparameter. The features of a variant token (any single SNP, INS, DEL) are deterministically distilled to a single vector in R*^D^*, that sums the individual encodings of geneID, positions and contents of variations. We sum rather than concatenating, because concatenation increases feature size and thus compute, while concatenating and projecting back to *D* is equivalent to summing and linearly mapping again. With large *D* feature interference is unlikely, therefore we follow the line of [22] and [11] where positional and feature encodings are simply added. Figure 2 shows the information flow of PLUME, while the following subsection formally define the encoding algorithms. The set of variants in a gene is represented by a set of such vectors. A subject can be represented as the complete set of its variants. The subject representation can be also organized hierarchically, most intuitively by partitioning the variants into gene-specific sets, pooling a representative vector per set, and representing the subject as an aggregate of gene-representative vectors.

**Figure 2:**
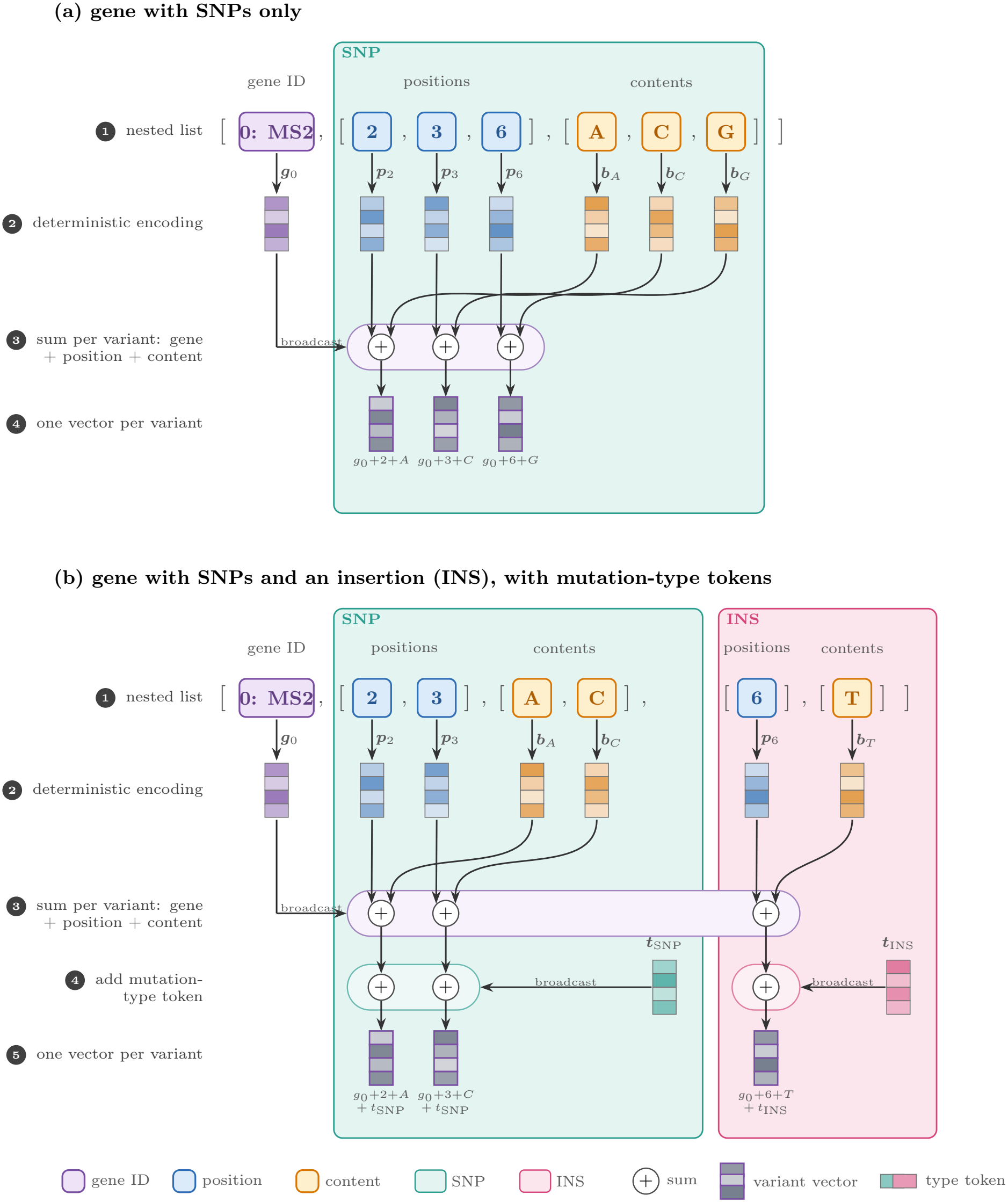
PLUME scheme: the gene-relevant nested list with mutation positions and contents becomes a sequence of variant encodings. Each basic element of the list has its deterministic encodings that are orderly aggregated. The illustration refers to a single gene of a single subject.

#### 2.3.1 PL: Positional-CDF, Locus frame

Positional information is defined relative to a specified reference coordinate system. Depending on the chosen level of representation, the coordinate origin may correspond to the beginning of the reference genome, a chromosome, or an individual gene as in the following. Although gene boundaries may depend on the reference genome, annotation release, and transcript definition, our method only requires the same coordinate convention to be applied consistently across the training and test data. Thus, our elective choice sets genes (loci) as the contextual frames of reference. The contextual frame of reference is represented with a *D*-vector uniquely associated with the gene (or context) in question. Starting from the number of genes *G* considered in a given application, we define the indexed set G = {**g**_1_*,..,* **g***_G_*} with **g***_i_* ∈ R*^D^*. The genes order is arbitrary, but constant. Each gene is thus uniquely associated with a random vector, statistically quasi-orthogonal to any other random vector in the set. Instead the actual positional index in the frame of reference needs a representation that can be ordered sequentially, and consistently. Traditionally, Transformers use sinusoidal positional encodings[22]: each index in a sequence of a maximal representable length is represented as a sum of sinusoids, so that close indices have similar representations and index offsets correspond to linear maps. However, sinusoidal positional encodings are not suited for inferring position distributions from their sum, making the predSEED method not only ill-posed[23] but also ill-conditioned[24, 25]. The *d*-th feature neuron of *D* would not intuitevely relate to any location of the reference frame. We therefore use Gaussian cumulative functions, avoiding vanishing gradients and obtaining *L*_2_ loss equivalence with Cramér distance[26]. Intuitively, a variant in a certain location *m* on the *x* axis is a point mass, that we soften into a sharp Gaussian probability density function (PDF) centered in *m*. Since we sample the *x*-axis at *D* locations to fill our positional vector, and since a Gaussian PDF ≃ 0 almost everywhere, we work with its cumulative distribution function (CDF). The activity of the *d*-th neuron is thus a response to the mutation’s position. Formally, let *m* ∈ [1 *…M*] ⊂ N be the integer positional index of the variant considered. *M* is the maximal position that can be encoded on the *x*-axis, and should be large enough to represent variants on the largest gene (or context) we want to analyze. We associate *m* to the CDF Φ*_X_* (*x*) = *P* (*X* ≤ *x*), for which *X* is the random normal variable of mean *µ* = *m* and *σ* is a fixed hyperparameter. Thus, with *X* ∼ *ϕ*(*x*; *µ* = *m, σ*), the CDF is:

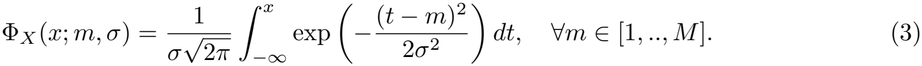

Equation 3 defines a sigmoid function between (0, 1) over the domain (−∞, ∞). The value of *m* shifts the inflection point, while the value of *σ* changes the slope at inflection and affects the positional resolution. We obtain the real-valued vector encoding **p** ∈ R*^D^* of the positional index by sampling Φ(*x*) at *D* equally spaced values *s_d_* ∈ [1*, M*].

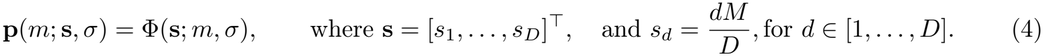

In deep learning, the Gaussian Error Linear Unit (GELU) is a common activation function defined using Φ(*x*; *µ* = 0*, σ* = 1), thus equation 4 can be rewritten also as:

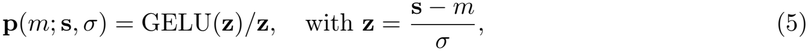

but this requires catching the special case for *z_d_* = *s_d_* − *m* = 0, that must yield 0.5. Since GELU itself is defined through the Gaussian CDF and the error function, we can finally rewrite and compute

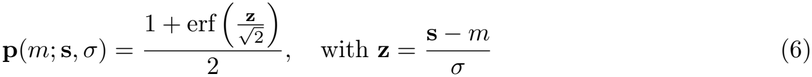

Therefore, given the encoding of the *i*-th gene **g***_i_* and the encoding of the *m*-th positional index **p**, we define the contextualized location encoding **l** ∈ R*^D^* for a variant in position *m* on gene *i* as:

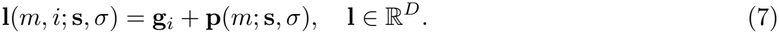

Figure 3 shows how sampling PDFs and CDFs works, yielding fixed sized vectors expressing the position of a single mutation, with their average expressing the distribution of a collection of mutations.

**Figure 3:**
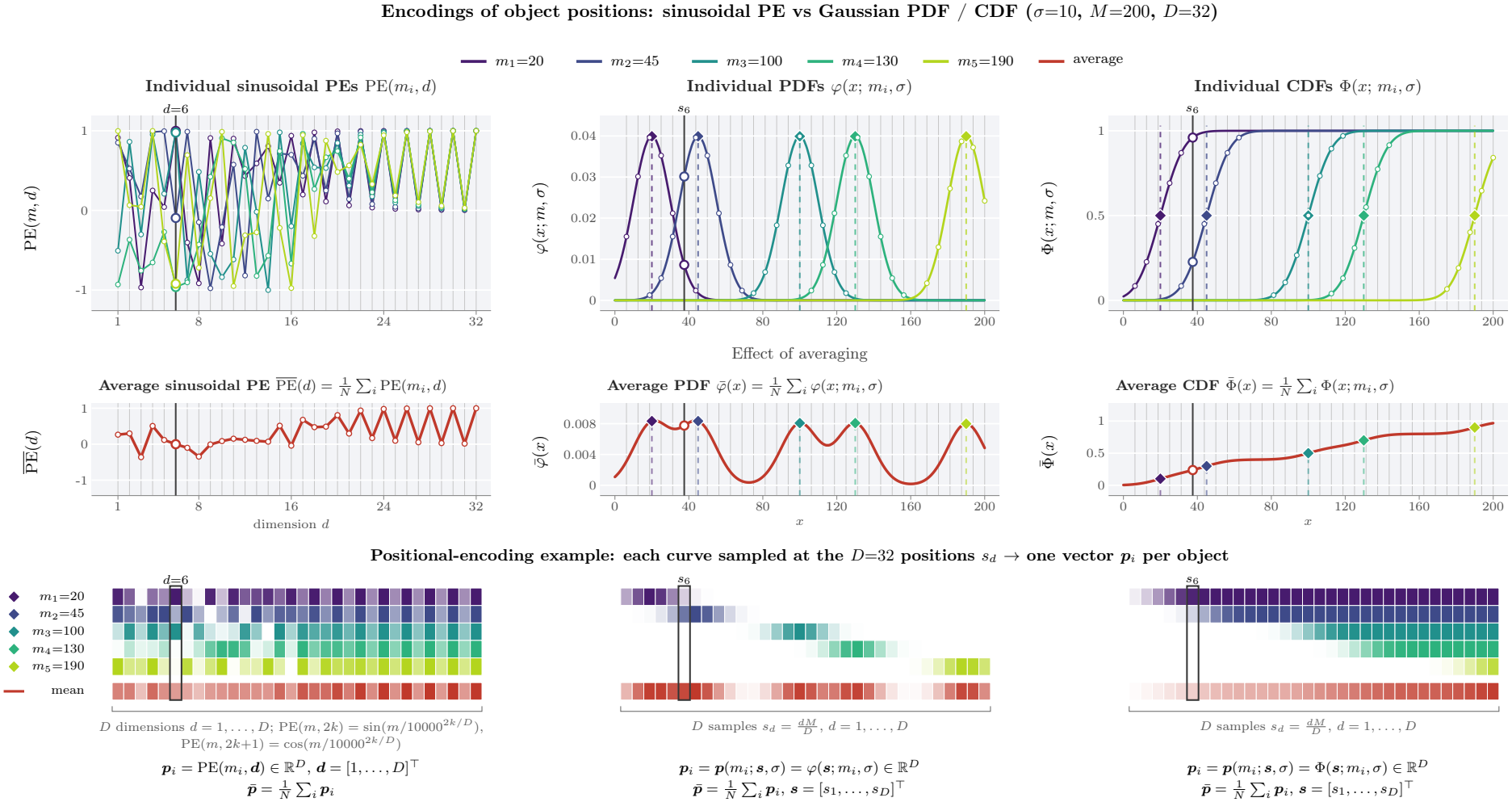
Positional information is encoded by sampling Gaussian CDFs centered at a mutation’s positional index. A set of mutations gives rise to an average positional profile that a model could predict during predSEED. Using CDF guarantees interpretable and smooth feature/neuron activity, and thus smooth gradients as well.

#### 2.3.2 U: Unit-base, content of variation

The content of nucleotide variants in DNA is one of the 4 nucleotides A, C, G, T. An optimal solution in this regard would be using one-hot encoding, a dictionary of *B* = 4 symbols as R^4^ vectors, its standard basis **e***_k_*, with *k* ∈ [1*,..,* 4]. To extend one-hot encoding in R*^D^* we can use “block-hot” vectors, creating a *B*-entries set B = {**b**_1_*,..,* **b***_B_*} of *D*-vectors, that maintain sparsity and orthogonality even when *B* ≠ *D*. Denoting the length of a block of dimensions *W* = *D/B*, with *D* divisible by *B*, each nucleotide is associated to a vector with a block of 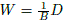 unit values, and 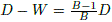 null values, with no overlapping 1s across encodings of different bases. For each *k*-th nucleobase (*k* = 1*,.., B*, *B* = 4), and with the standard basis vectors **e***_i_* of R*^D^*, we define **b***_k_* as the sum of the basis vectors relevant to the *k*-th block of *W* dimensions:

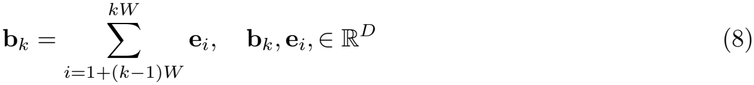

or equivalently, considering the standard basis **e***_k_* of R*^B^* and the vector of ones in R*^W^*, using Kronecker’s product:

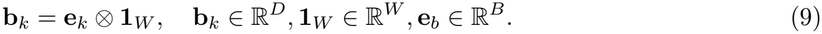

When the method is applied to RNA sequences, despite the T nucleotide substitution with the U nucleotide, the method is equal. When it is applied to amino acid sequences, *B* = 20, and the following process is structurally the same; for single codons *B* = 64.

#### 2.3.3 M: Mutation-type information

In the experiments hereby presented, we focus only on SNPs. However, we can extend the encoding with information on which type of variants we are considering, when dealing with more than one among SNP, INS, DEL. As with genes (or chromosomes), the categorical quality of variants can be encoded with quasi-orthogonal random vectors in R*^D^*, collected in a set T of up to 3 entries for SNP, INS, DEL respectively. Consequently we have a variant-type encoding defined by

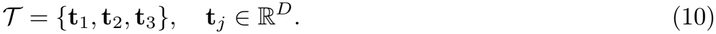

When there is only one type of variant, as in our SNP-only experiments, this embedding can be instead set to all 0s and ignored.

#### 2.3.4 E: complete Encoding

The complete encoding of a single variant (token) in location *m* ≤ *M* of the *i*-th gene of G, consisting of the *j*-th variant type of T, and containing the *k*-th nucleotide among B, is the vector **x**(*m, i, j, k*) ∈ R*^D^*, defined as:

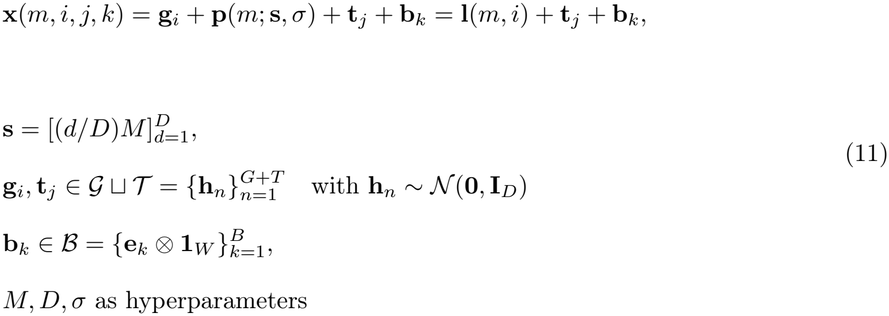

For each gene and subject considered, the input to the model is the set of *N* token encodings that characterize the variants in the subject’s gene, X = {**x**_1_*, …,* **x***_N_*}. The set quality is invariant to orderings, as long as each variant token encodes its relative position *with respect to its locus*. The collection is then embedded into a single vector **z** ∈ R*^D^*, thus representing compactly the subject’s gene.

### 2.4 RAVEN: Model architecture

The set X of token encodings for a single subject’s gene can be treated as a tensor in R*^S×D^*, where *S* is the set cardinality i. e. the number of variants the subject carries, and *D* is the embedding dimension. The tensor enforces an arbitrary ordering along its *S* axis, on top of the properly encoded positional information. The physical order in which variants appear is meaningful information encoded in **p** and thus **x**. For this reason, architectures that maintain permutation invariance with respect to *S*-order are all viable architectures for our scope. We thus propose a Transformer encoder, stripped of positional encoding along the *S* axis. For Transformers, the Multihead Attention (MHA) blocks project and interpolate token embeddings among each other, while the Feed-Forward Networks (FFNs) map them nonlinearly and independently. MHA is permutation invariant: it acts along *D* when projecting, and along *S* when interpolating with permutation invariance. FFN maps along *D* only. Our RAVEN backbone is a Transformer encoder with pre-layer[27] RMSNorm[28], MHA with head-specific sigmoid gates[29], and SwiGLU[30] FFN. Optionally for predSEED trained models and necessarily for autoSEED model, the input MHA is a MultiHead Cross-Attention (MHCA) rather than Self-Attention (MHSA) block, basically downsampling inputs. The model processes batches of data represented as tensors X ∈ R*^Q×S×D^*, for mini-batches of *Q* subjects’ genes. The gene variants collections are then embedded into single vectors **z** ∈ R*^D^*, stacked in the tensor Z ∈ R*^Q×^*^1^*^×D^*, thus representing compactly the subject’s gene.

### 2.5 SEED: Training schemes

Self-supervised learning does not require external covariates in order to optimize the model’s parameters. We propose two non-exclusive SEED schemes that make use of the data themselves, and their statistical features. predSEED is a discriminative and predictive scheme, that requires separately computing variant counts and variant positional distributions by nucleotide and type, directly from the input. autoSEED requires only the encoded data, and an architecture that makes non-trivial the task of projecting and reconstructing embeddings through a latent space.

#### 2.5.1 predSEED

The set of token embeddings has varying cardinality, but our aim is representing a subject’s gene with one fixed-size embedding. The final representation of the collection must be reduced, either at the final stage through weighted averages (linear map, global average pooling, cross-attention with a seeding vector), or in a multi-stage fashion (using a CLS token that interpolates the other embeddings at each layer, and that is extracted at the end of the encoder). We choose to append a CLS token to the gene variants collection, and then pool it at the output. This condensed representation **z**(X*_i_*) ∈ R*^D^* is then fed to an auxiliary model specifically built to predict the total variant count and the position of variants of a given base and of a given type. The simplest such model is a Multi-Layer Perceptron (MLP) that predicts variant counts and positions, by base and type of mutation. The average of positional vectors reflects the distribution of variants, and motivates the choice of Gaussian encodings over sinusoidal encodings, thus being the prediction target. On the *i*-th gene of the *c*-th subject (omitted for simplicity), the *B* ×*T* target vectors are computed as 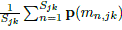, for each *j*-th content and *k*-th type. An auxiliary MLP head takes as input **z***_i_* and approximates the *B* × *T* averages of positional vectors, predicting how each kind of base and variant is physically distributed. On the same gene and subject, the total numbers of mutations by nucleobase and type are *S_jk_*, and an auxiliary MLP head also predicts *B* × *T* values approximating a monotonic function of the variant counts *S_jk_*. Decoupling the variant counts from their positions, and averaging instead of adding relieves the model from the burden of predicting vectors with largely varying magnitudes. Overall the process turns the unordered, variable-size set of scalar positions {*m_n,jk_*} into a fixed-length (*D*), permutation-invariant, differentiable vector, and a separate variant magnitude, i. e. a function of the number of variants which is the cardinality of the input set. Finally, the gene identity itself should be predicted, and instead of using classification and cross-entropy we directly predict the gene ID embedding. For each *j*-th variant type and *k*-th base, the outputs 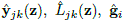*_i_* must predict the target vector **y***_jk_* and scalar *L_jk_* encoding the positional distribution and quantity of variants, and **g***_i_*:

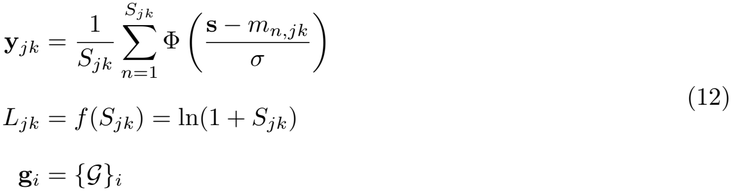

The distribution of gene variants is thus represented by the cumulative distribution function associated with a Gaussian Kernel Density Estimation (KDE). The hyperparameter *σ* controls resolution and interacts with the sampling rate *M/D* to determine the extent of aliasing.

#### 2.5.2 autoSEED

Autoencoding through a latent representation is an effective self-supervised technique, where the input itself serves as supervising signal. Transformer encoders do not reduce the set cardinality or sequence length of token embeddings, however MHCA allows to have different sized sets for queries and key-values. The whole autoencoder performs respectively nonlinear decomposition and nonlinear reconstruction of inputs, with 2 MHCA layers at the input of RAVEN encoder, and in the decoder. For this reason, RAVEN in autoSEED includes a fixed-sized collection of *Z* (hyperparameter) learnable *D*-vectors U = {**u**_1_*, …,* **u***_Z_*} as parameters that serve to pool the input set. After processing along the RAVEN backbone, in the decoder this set of token embeddings functions as a basis of vectors that are interpolated to rebuild the input. Operationally, the latent collection acts first as query set in the input decomposing MHCA, and last as key-value set in the decoder reconstructing MHCA. autoSEED is compatible with predSEED, as long as the predictive head is fed a single vector **z**(U*_i_*) (again either averaging the latents or appending and extracting a CLS token). Such compatibility and the fixed size of the token sets processed by the RAVEN backbone make the case for using U also in stand-alone predSEED.

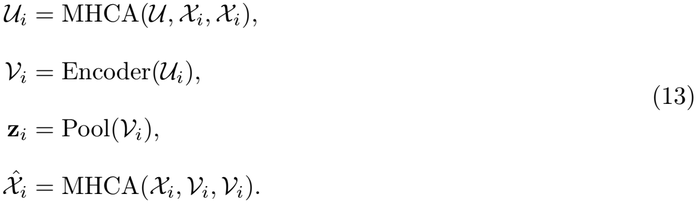

Equation 13 shows the principle of using latents as query set, transforming them with a MHSA-based encoder, and using the final block’s latents as a key-value pair. The vector **z***_i_* can be fed in parallel to

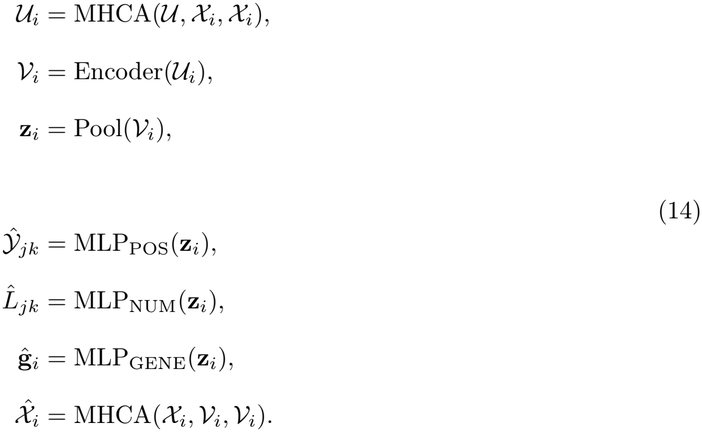

**Figure 4:**
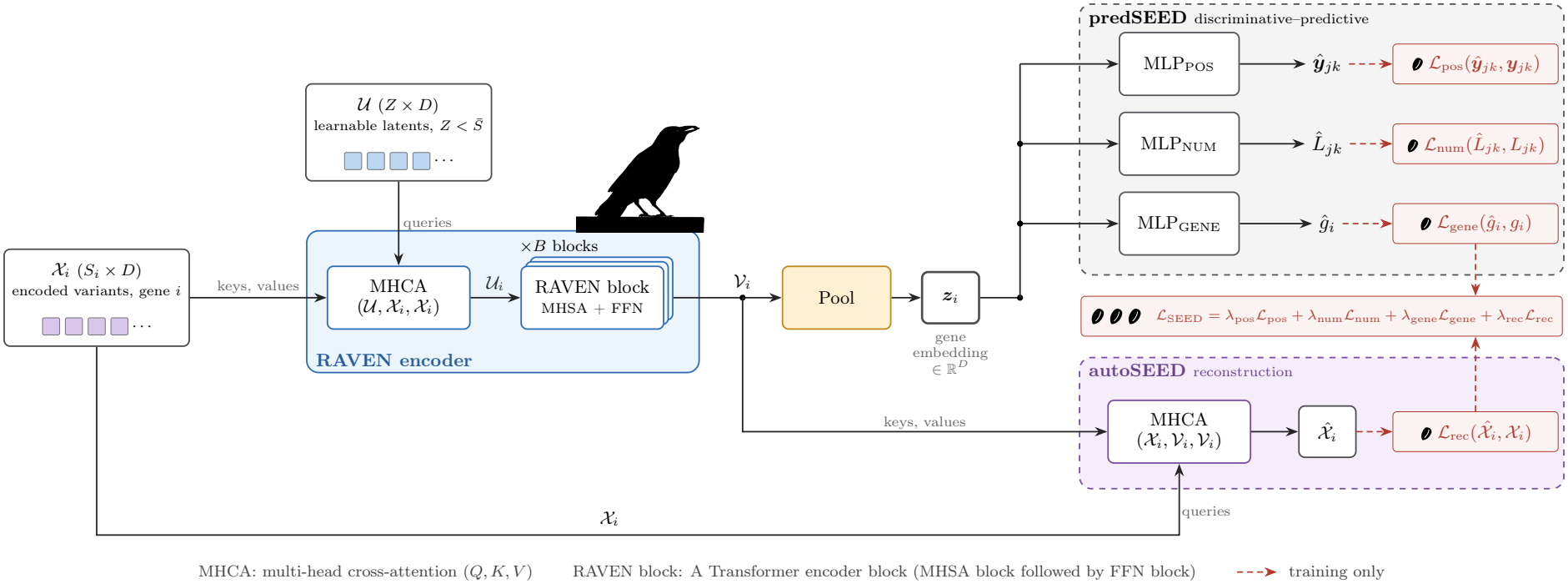
RAVEN trained with SEED: predSEED (auxiliary heads) and autoSEED (reconstruction). the auxiliary head for discriminative-predictive task. Thus the full learning framework becomes

### 2.6 Other sequences, other scales

PLUME as described can be applied to sequences of nucleobases, sequences of amino acids, and more generally to sequences of symbols, especially where it holds that cross-subject variation is a fraction of whole sequences. Considering the adjacent domain of proteins as amino acid sequences, coding genes and proteins can equivalently be encoded as vectors in sets G or P, and another hierarchy could be codified by a set of vectors S for species, in the setting of comparative biology. The nucleotide encoding is substituted with the amino acid encoding: maintaining the set name B, there are now *B* = 20 entries, and given the redundancies and adjacencies in the genetic code, it is arguably more effective to resort to learnable encodings initialized with **b***_k_* ∼ N(**0**, **I***_D_*) instead of designing a scheme that conserves the edit distance between the original nucleobase triplets or using “block-hot” encodings.

The output embeddings described until equation 14 are relative to a gene instance in a specific subject from a population. Subject embeddings can be derived by concatenating, bagging, or averaging gene embeddings. Since variants in a gene are generally occurring independently from variants in other genes, such subject embeddings are expected to have no salient structure and behave mostly following ∼ N(**0**, **I***_D·G_*), especially when studied under a PCA rotation with truncation. Deviations from such expectation may be of specific importance and guide further analysis. Depending on the domain and objective, it is possible to train a downstream model that associates gene-level bags-of-embeddings to single subject-level embeddings. One such training scheme could be contrastive learning, self-predictive learning, reconstruction learning, or discriminative-predictive learning based on complex phenotype covariates.

### 2.7 Evaluation, validation by downstream performance

Evaluation of embeddings output by our methodology consists in exploratory analysis and visualization of encoded information, as well as usefulness in downstream classification tasks, and opportunity for new approaches. Considering the step of assessing encoded information, we plot and measure how encoded information emerges in embedding space. Directions in embedding space are desired and expected to align with properties of the input variants, in forms such as gene-specific clusters, gene agnostic gradients of variant counts, clusters based on common SNPs with specific substitute bases, and so forth. Given the high-dimensionality of embedding space, we perform PCA and t-SNE[31] for visualization. Considering usefulness in downstream tasks, we employ subject-wise concatetations and averages of gene embeddings, classifying subject embeddings.

We ask two questions for each of the three species studied: humans (ALS), *Mycobacterium tuberculosis*, and dogs (breeds). First, does the compression preserve the key properties of the data it was computed from? Second, does the resulting representation support classification as accurately as the raw genotypes it replaces? Both arms of every comparison share a protocol that differs only in the input features. RAVEN was pretrained on all subjects without labels (transductive); classifiers were trained and evaluated within folds. We split subjects in 5 folds, stratified by target label, and fit logistic regression models on the training folds, with *ℓ*_1_ and *ℓ*_2_ regularization, implemented with scikit-learn[32]: we report mean and standard deviation of balanced accuracy and F1 score across test folds.

### 2.8 Computational resources

Experiments are implemented in PyTorch^1^ (version 2.0.1) and sci-kit learn^2^ (version 1.9.1). Experiments are run on a computing node with 64 Intel(R) Xeon(R) Silver 4314 CPU @ 2.40GHz, connected to a NVIDIA A30 Tensor Core GPU with 24 GB of GPU memory. The code to replicate our results will be made available for research purposes, no commercial use, upon publication.

## 3 Results

Table 2 reports both arms of each comparison together with two derived measures. The first is the input width compression factor *C*_feat_ computed from the polymorphic positions for the raw genotype, and *D* or *G* · *D* for the embeddings, with *G* genes at *D* = 128 dimensions each. Retention, *R*, is the ratio between balanced accuracy obtained from the embeddings, over the one obtained from the raw genotype. Full results for all model and tasks are in the Appendix. The compression factor in sequence length, from full genetic sequence to PLUME encoding of SNPs depends on species, gene, VCF settings: on average for the human genome, considering 3Gbp full and 5Mbp of SNPs, it would be ×600 in sequence length *L*, with attention computational requirements scaling as *O*(*L*^2^).

**Table 2:** Subject-level classification: raw genotype vs. the best of four RAVENs (selected by balanced accuracy). 5-fold stratified CV, logistic regression; values are fold means. *C*_feat_: feature compression factor (raw features / embedding features). *R*: balanced accuracy of the embedding relative to raw genotype. Canine task: tested case vs. control. ALS raw baseline: elastic-net LR with balanced class weights. ALS embeddings: 128 × 55 = 7,040 features, reduced by PCA (98% variance) to 8 components (median over folds) before LR; *C*_feat_ given before/after PCA. Full results in Table 3.

| Cohort | Representation | Features | *C*<sub>feat</sub> | BA | Macro F1 | *R* |
|---|---|---|---|---|---|---|
| *M. tuberculosis* (*n* = 2,581) | Raw genotype | 2,539 | — | **0.8937** | **0.9011** | — |
|  | predSEED RAVEN<br>(w/o MHCA) | 128 | 19.8× | 0.8779 | 0.8870 | 98.2% |
| Canine (*n* = 823) | Raw genotype | 1,026 | — | 0.5854 | 0.5841 | — |
|  | SEED RAVEN | 128 | 8.0× | **0.6150** | **0.6161** | **105.1**% |
| ALS (*n* = 939) | Raw genotype | 114,065 | — | 0.5304 | **0.5342** | — |
|  | autoSEED RAVEN | 7,040<br>→ 8 | 16.2×<br>14,258× | **0.5409** | 0.3878 | **102.0**% |

### 3.1 Mycobacterium tuberculosis

Gene embeddings demonstrate the capability to preserve key properties of data. Projecting the embeddings along principal components separates the four major lineages into distinct regions (Figure 5 shows the embeddings from an autoSEED trained RAVEN). Coll et al. [33] report the same lineage organization for this species, from a principal-component analysis of 102,160 genome-wide SNPs across 6,465 isolates. Our encoder saw no lineage and no resistance label during training, and recovers that structure from a 63-gene panel.

**Figure 5:**
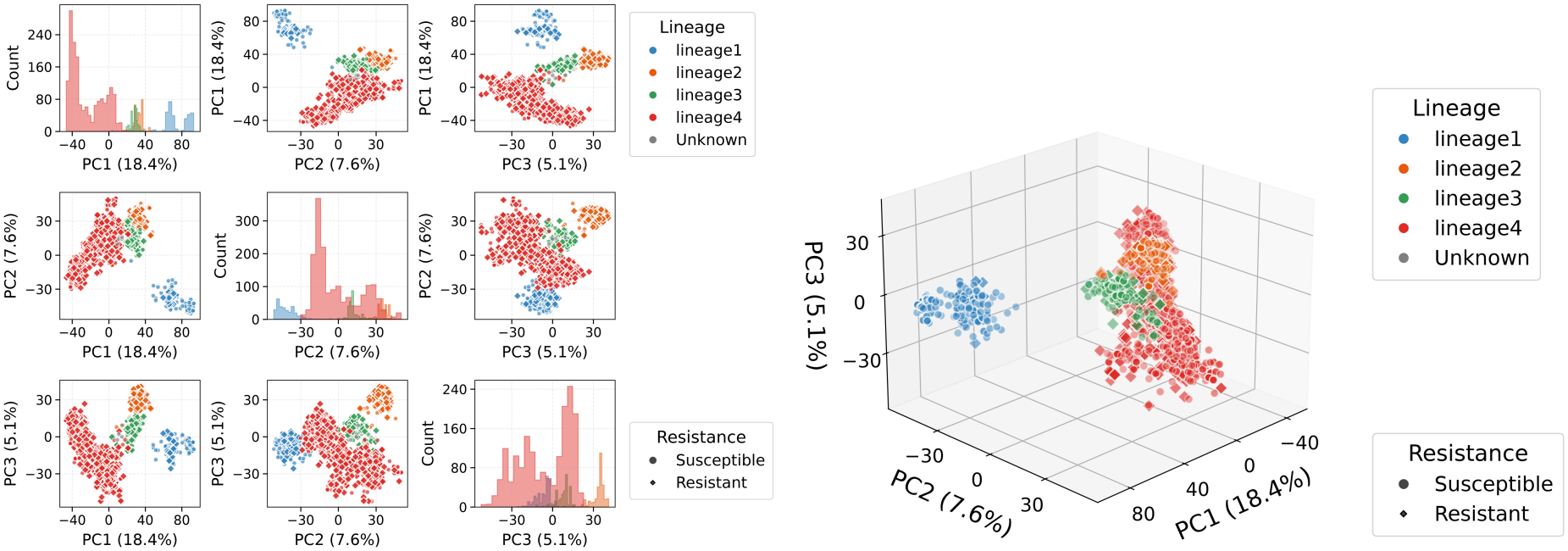
Each of the 2,577 *M. tuberculosis* isolates for which a lineage could be called is represented by concatenating the autoSEED RAVEN gene embeddings where it carries variants, and null 128-vectors otherwise; the resulting embeddings are projected on their principal components. Markers are shaped by antibiotic resistance, and colored by lineage label.

The embeddings from the predSEED-trained RAVEN without cross-attention classify resistance at (87.79 ± 2.52)% balanced accuracy against (89.37 ± 0.82)% for the raw genotype. We thus preserve up to a factor of 0.9823 of full-input performance, with a factor of 0.0504 in features width.

### 3.2 Canine cohort

A t-SNE projection of the embeddings resolves the breed groups into separate clusters (Figure 6). Wolfhounds, boxers and bulldogs occupy isolated regions. The two retriever groups sit adjacent and partially overlap, which matches their closer ancestry.

**Figure 6:**
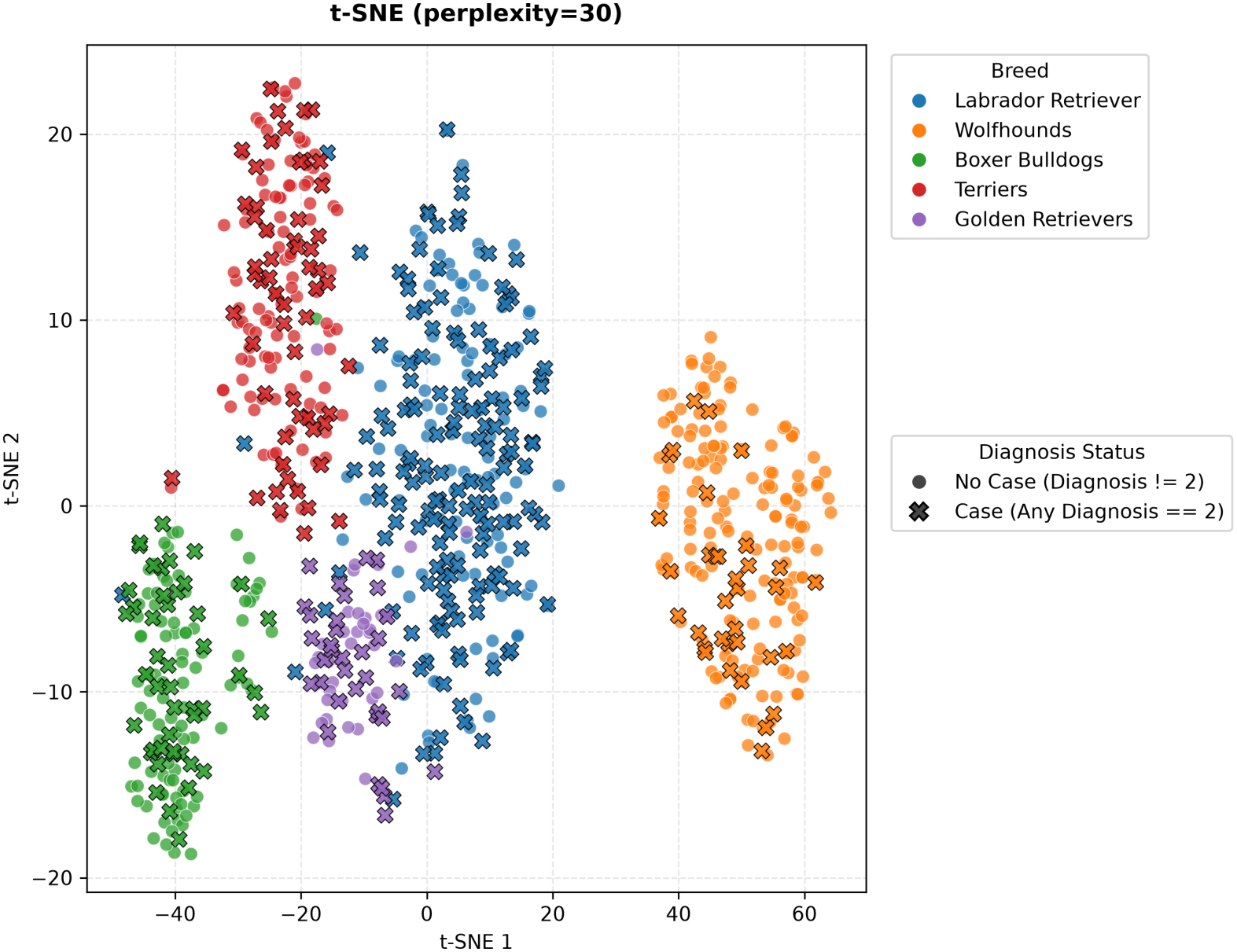
Subject-level t-SNE embeddings, averaging the autoSEED gene embeddings of each of 823 dogs, colored by breed group. Wolfhounds, boxers and bulldogs form separated clusters, while the two retriever groups sit adjacent and partially overlap, even in PCA space. No breed label or morphological data is used in training the encoder.

On the pooled diagnosed/undiagnosed variables the embeddings from the RAVEN trained with full SEED reach (61.50 ± 2.30)% balanced accuracy against (58.54 ± 4.22)% for the raw genotype. When segregating by diagnosis type, limiting to breeds tested for each case, all performances drop between chance level and 60% depending on disease, following the shrinking of support groups. Meanwhile, breed is classified with at least (96.77 ± 1.94)% balanced accuracy using embeddings from the predSEED RAVEN without cross-attention. The feature compression factor is 8.

### 3.3 Amyotrophic lateral sclerosis

Classification is stuck close to chance level with raw data, and embeddings do not seem to uncover significantly more signal. On the embeddings from the autoSEED trained RAVEN, the logistic model reaches (54.09 ± 2.84)% balanced accuracy, with F1 score ≤ 0.5. Without proper regularization, all models and input combinations toggle between constant majority-class prediction, or totally random prediction, keeping balanced accuracy on (50 ± *ɛ*)%.

## 4 Discussion

In this work we stand on two observations. On the one hand, raw genetic data are large and “fat” (millions to billions of features per individual), however individual differences are sparse with respect to overlaps and alignments. The complexity of data make the very formulation of hypotheses challenging, and the automated search for patterns essential. On the other hand, Transformer-like models are very general and powerful learners that seldom require radical architecture changes, and often thrive on high-quality inputs and meaningful learning objectives. Deep learning has tackled tasks once thought insurmountable in domains such as vision, language, and open solution games, as long as it accessed large data collections, large computational resources, and apt assumptions or inductive biases. As it turns out, many problems can be defined as differentiable transformations of a set of tensors into another set of tensors. We thus focus on developing tokenizations and encoding methods that translate genotype variations from a reference into a set of vectors with PLUME, allowing RAVENs to take advantage of the input representation. We design the SEED training methods to preserve domain relevant information, namely the location, type, and content of such genetic variation, through effective data compression, without external supervision. Finally, we deploy trained RAVEN models both as a signal-to-noise ratio enhancement of our samples, and as a step towards optimizing compute budget, dataset size and number of parameters for downstream models. We verify how the compression schemes indeed preserve phenotype information, e. g. with embedding spaces that preserve phylogenetic structures of bacteria and dog breeds, as well as through downstream predictive performance of disease cases, even in pathologies with complex and unsolved etiology such as ALS, far from being reduced to known genetic factors. Furthermore, we explicitly present PLUME extension to RNA and amino acid sequences, hopefully promoting the development of a wider range of deployments of our techniques, leaving tests in these adjacent domain as future directions. The simple choice of discarding the non-varying part of DNA sequences has the single largest impact on computing costs, with cuts that democratize the study of single genes or small-genome species to the broad set down to single-GPU laboratories. In principle, CNNs, SSMs and hybrid architectures can all process whole-genome sequences, while BERT-like Transformers may be limited by fixed positional encoding; however models tend to degrade in performance, if not break, at large context size. For comparison, modern open weights LLMs advertise ∼1M tokens of contexts for decoder-only architectures[34][35], while encoder-only models reach up to 32k tokens by substituting the original Transformer operations with efficient alternatives[36]. Our combination of per-gene partition and variant-only tokenization is a promising path forward. The RAVENs are effective genetic fingerprinting tools, and they preserve meaningful relationships, such as phylogenetic distance as Euclidean distance in embedding space. Trained embedding spaces are promising tools of knowledge discovery for these very reasons, since many genetic relationships require high-dimensional multivariate statistics that are hard to compute and require large data collections to be robust, while our models can be trained on random synthetic variations and still compress input data deterministically into the post-training space, grounding open-ended questions, visualization, exploratory analysis and clustering to a straight-forward mechanism.

### 4.1 How embeddings contribute downstream

Table 2 collects the three classification experiments, while figures 6 and 5 exhibit the principal components of the embeddings space. Three readings follow.

First, the embedding spaces retain population structure. Lineages in the bacterial cohort and breed groups in the canine cohort emerge as separated regions under linear and non-linear projections, with no such label available to the encoder during training.

Second, the representation compresses the reference sequence substantially. Compression against the genotype matrix follows how densely the panel is polymorphic, while the subject embedding width is fixed or tracks the number of concatenated genes, not the number of variant positions. The human panel yields 114,065 positions and the embedding is 16-fold smaller even when concatenating the gene embeddings, and even more compressible by PCA. However it is hard to evaluate the opportunity cost of compression in the regime of very low accuracy.

Third, the embeddings may gain most where the panel is polygenic and high-dimensional. ALS risk spreads across many weakly contributing positions, most cases carry no known pathogenic variant, and the matrix holds 113,369 features for 939 subjects. A classifier reading those raw columns estimates far more parameters than its samples constrain. Drug resistance in M. tuberculosis sits at the other end, carried by a small set of characterized mutations that the variant matrix already isolates. Compression still holds most of what the genotype offers there. The canine cohort answers a different question. Its case class pools five conditions of unrelated aetiology, each ascertained in a different breed group, so being a case means something different in each. The embeddings resolve those groups into clean clusters (Figure 6), recovering the ancestry that organizes the cohort.

The indecisive results on ALS stem from two separate issues. On the one hand, the dataset is highly unbalanced, and in particular it subsamples controls, making unlikely the possibility of implicitly developing a sort of normative model to recognize pathological differences. On the other hand, the target variable is not strongly associated with any SNP on known genes: while some very rare mutations are known to largely increase the risk for ALS, they are repeats that would be modeled as INS, and the pathological cohorts overall do not share such simply recognizable and general patterns as SNPs (compared to sickle cell anemia, for example). While the failure to recover strong signal is not sufficient to prove the lack of said signal in our selection of raw features or in our compression with PLUME and SEED-trained RAVENs, the results motivate additional analyses integrating insertion and deletion, as well as larger cohorts balanced by more controls. Importantly, whenever the signal is manifest by a baseline model, it is also recovered by RAVEN embeddings with at least 85% of performance with less than 13% of features.

The application of AI to biology, and in particular to genomics, has a huge potential. The ever larger quantity of data make computer methods necessary for processing. The complexity of data make the very formulation of hypotheses challenging, and the automated search for patterns essential.

### 4.2 Limitations

The presented technique is limited by its defining discard of the reference sequence, that is left without an explicit representative vector. In some applications the reference sequence could be the “modal” sequence, the sequence of the most common variants per position; in other applications it could be the sequence defining a randomly or otherwise chosen subject. As a consequence, it is possible for a reference subject to not be associated to any drift vector, which may be relevant or detrimental depending on the study. In general, the shared parts of a species genome are predominant and contain information that contextualizes variants, characterizes species, and are moreover not fully understood. Our models cannot access all the genomic context that full-sequence models such as Evo-2 can capture at least in principle. Another unavoidable constraint is the information loss in the compression stage, that is made by a black-box or rather a neural network that has no more transparent form than the explicit mathematical expression of its million parameters nonlinear transformation. The opacity of the embedding process can be turned into a feature, such as privacy-preserving applications in genetics: the embeddings at the same time resolve individuals without collision, while being not directly reversible to the specific genetic sequence without both the embedding model and the VCF settings. Overall, we believe we sit on an interesting information-computation trade-off line.

### 4.3 Future directions

The first step towards expanding RAVENs application is including large datasets with SNPs and INDELs. For several modalities, there are statistically fitted scaling laws that tie compute budget, dataset size, model size, and the best achievable test loss after training. We leave the specification of such scaling laws for SEED pre-training of RAVENs for future work, including the specification of effects in balancing synthetic and measured data. Regardless, many datasets and downstream application have been left out of the scope of this paper. Concurrently, we seek to align RAVEN genetic embeddings with data from multiple-subject single-cell transcriptomics, transcriptional atlases, as well as multimodal measurements of genetically rooted phenotypes such as structural imaging of the brain. We wish to pursue both in-training alignment (e. g. alignment as supervision), as well as post-hoc fusion, and encourage researchers to explore such applications in multiple domains while we maintain methods grounded in compute accessibility. As described in our methods, PLUME, RAVEN and SEED can be extended to biological sequences such as RNA and proteins, tokenized by nucleotides or codons, and by amino acid respectively. These different sequences open up further pretraining and validation possibilities. Meanwhile, mechanistic interpretability on RAVEN models may foster not only an understanding of their functions in the language of biology, but also new perspectives on biological data mining and discovery that we set to characterize in upcoming work.

## 5 Conclusions

We present

- PLUME: a technique that considers residual variations from a genetic template, tokenizes the type, location and content of these variations;
- RAVEN: a Transformer-like model that compresses the collected variations of an individual’s gene, chromosome, or genome into a dense vector embedding;
- SEED: a self-supervised technique with a loss optimized for information compression.

We show how the resulting embeddings remarkably preserve genotype and phenotype information, serving as both an exploratory embedding space as well as input data for downstream models. Our techniques cut the computational requirements for training and inference by orders of magnitude, compared to sequence models applied at the nucleotide or *k*-mer level, moving the cost-optimal frontier of model development and potentially allowing both small laboratories to train their own models, and big laboratories to shift their costs and accelerate research. While the commercial exploitation of the technique is subject to patent filing No. 102026000024964, open research use is encouraged even in extended domains, as the methodology described can be extended to RNA, peptide and protein applications, and the code is available for non-commercial use.

## 6 Acknowledgment

This work was funded by the European Union’s Horizon Europe programme through the HEREDITARY project (grant agreement No. 101137074). All authors are listed as inventors on a patent application jointly filed by University of Padua and University of Applied Sciences Western Switzerland (HES-SO Valais), covering the methods described in this manuscript.

## 7 Appendix

**Table 3:** Full subject-level classification results for raw genotype and all four RAVENs. 5-fold stratified CV (seed 42), logistic regression; mean ± std over folds. *C*_feat_: feature compression factor (raw features/embedding features). *R*: balanced accuracy relative to raw genotype (ALS: relative to the elastic-net baseline); bold when *R* ≥ 100%. Bold BA and Macro F1: best value per task. ALS: the *ℓ*_2_ baseline is the default LR; the elastic-net baseline uses *C* = 0.2, *ℓ*_1_ ratio 0.5 and balanced class weights (SAGA did not converge within the iteration limit in any fold). ALS embeddings (128 × 55 = 7,040 features) were reduced by PCA retaining 98% of variance before LR; the number of components is the median over folds, and *C*_feat_ is given before/after PCA.

| Task | Representation | Features | *C*<sub>feat</sub> | BA | Macro F1 | *R* |
|---|---|---|---|---|---|---|
| ***M. tuberculosis*** |  |  |  |  |  |  |
| Label<br>(*n* = 2,581) | Raw genotype | 2,539 | — | **0.8937** ± 0.0082 | **0.9011** ± 0.0066 | — |
|  | predSEED RAVEN<br>(w/o MHCA) | 128 | 19.8× | 0.8779 ± 0.0252 | 0.8870 ± 0.0240 | 98.2% |
|  | predSEED RAVEN | 128 | 19.8× | 0.8575 ± 0.0228 | 0.8692 ± 0.0213 | 95.9% |
|  | SEED RAVEN | 128 | 19.8× | 0.8671 ± 0.0224 | 0.8785 ± 0.0171 | 97.0% |
|  | autoSEED RAVEN | 128 | 19.8× | 0.8571 ± 0.0269 | 0.8670 ± 0.0239 | 95.9% |
| **Canine** |  |  |  |  |  |  |
| Tested case<br>(*n* = 823) | Raw genotype | 1,026 | — | 0.5854 ± 0.0422 | 0.5841 ± 0.0419 | — |
|  | predSEED RAVEN<br>(w/o MHCA) | 128 | 8.0× | 0.5983 ± 0.0286 | 0.5975 ± 0.0311 | **102.2**% |
|  | predSEED RAVEN | 128 | 8.0× | 0.5997 ± 0.0261 | 0.5995 ± 0.0284 | **102.4**% |
|  | SEED RAVEN | 128 | 8.0× | **0.6150** ± 0.0230 | **0.6161** ± 0.0240 | **105.1**% |
|  | autoSEED RAVEN | 128 | 8.0× | 0.6126 ± 0.0186 | 0.6138 ± 0.0195 | **104.6**% |
| Breed<br>(*n* = 823) | Raw genotype | 1,026 | — | **0.9992** ± 0.0016 | **0.9983** ± 0.0034 | — |
|  | predSEED RAVEN<br>(w/o MHCA) | 128 | 8.0× | 0.9677 ± 0.0194 | 0.9707 ± 0.0155 | 96.8% |
|  | predSEED RAVEN | 128 | 8.0× | 0.9694 ± 0.0129 | 0.9736 ± 0.0126 | 97.0% |
|  | SEED RAVEN | 128 | 8.0× | 0.9775 ± 0.0060 | 0.9782 ± 0.0044 | 97.8% |
|  | autoSEED RAVEN | 128 | 8.0× | 0.9698 ± 0.0177 | 0.9719 ± 0.0171 | 97.1% |
| Epilepsy<br>(*n* = 198) | Raw genotype | 1,026 | — | **0.6421** ± 0.1157 | **0.6396** ± 0.1091 | — |
|  | predSEED RAVEN<br>(w/o MHCA) | 128 | 8.0× | 0.6053 ± 0.0475 | 0.6016 ± 0.0452 | 94.3% |
|  | predSEED RAVEN | 128 | 8.0× | 0.6077 ± 0.1252 | 0.5924 ± 0.1190 | 94.6% |
|  | SEED RAVEN | 128 | 8.0× | 0.6259 ± 0.1143 | 0.6355 ± 0.1212 | 97.5% |
|  | autoSEED RAVEN | 128 | 8.0× | 0.5798 ± 0.0841 | 0.5783 ± 0.0857 | 90.3% |
| GC<br>(*n* = 137) | Raw genotype | 1,026 | — | **0.5943** ± 0.0483 | **0.5908** ± 0.0574 | — |
|  | predSEED RAVEN<br>(w/o MHCA) | 128 | 8.0× | 0.5495 ± 0.0701 | 0.5454 ± 0.0716 | 92.5% |
|  | predSEED RAVEN | 128 | 8.0× | 0.5589 ± 0.0718 | 0.5536 ± 0.0731 | 94.0% |
|  | SEED RAVEN | 128 | 8.0× | 0.5564 ± 0.0909 | 0.5523 ± 0.0983 | 93.6% |
|  | autoSEED RAVEN | 128 | 8.0× | 0.5698 ± 0.0588 | 0.5687 ± 0.0605 | 95.9% |
| Lymphoma<br>(*n* = 72) | Raw genotype | 1,026 | — | **0.7083** ± 0.1076 | **0.7050** ± 0.1083 | — |
|  | predSEED RAVEN<br>(w/o MHCA) | 128 | 8.0× | 0.5905 ± 0.2342 | 0.5880 ± 0.2345 | 83.4% |
|  | predSEED RAVEN | 128 | 8.0× | 0.5250 ± 0.1522 | 0.5233 ± 0.1508 | 74.1% |
|  | SEED RAVEN | 128 | 8.0× | 0.6048 ± 0.0795 | 0.5957 ± 0.0752 | 85.4% |
|  | autoSEED RAVEN | 128 | 8.0× | 0.5792 ± 0.1521 | 0.5746 ± 0.1502 | 81.8% |
| MCT<br>(*n* = 258) | Raw genotype | 1,026 | — | **0.5818** ± 0.0413 | **0.5778** ± 0.0447 | — |
|  | predSEED RAVEN<br>(w/o MHCA) | 128 | 8.0× | 0.5627 ± 0.0122 | 0.5616 ± 0.0122 | 96.7% |
|  | predSEED RAVEN | 128 | 8.0× | 0.5486 ± 0.0161 | 0.5451 ± 0.0158 | 94.3% |
|  | SEED RAVEN | 128 | 8.0× | 0.5658 ± 0.0498 | 0.5625 ± 0.0505 | 97.2% |
|  | autoSEED RAVEN | 128 | 8.0× | 0.5358 ± 0.0582 | 0.5303 ± 0.0624 | 92.1% |
| PSVA<br>(*n* = 158) | Raw genotype | 1,026 | — | 0.4534 ± 0.0574 | 0.4486 ± 0.0593 | — |
|  | predSEED RAVEN<br>(w/o MHCA) | 128 | 8.0× | **0.5778** ± 0.1231 | **0.5740** ± 0.1305 | **127.4**% |
|  | predSEED RAVEN | 128 | 8.0× | 0.5019 ± 0.0323 | 0.5004 ± 0.0320 | **110.7**% |
|  | SEED RAVEN | 128 | 8.0× | 0.4858 ± 0.0956 | 0.4774 ± 0.0957 | **107.1**% |
|  | autoSEED RAVEN | 128 | 8.0× | 0.4756 ± 0.1097 | 0.4689 ± 0.1074 | **104.9**% |
| **ALS** |  |  |  |  |  |  |
| Case vs.<br>control<br>(*n* = 939) | Raw genotype<br>(LR, ℓ<sub>2</sub>) | 114,065 | — | 0.4929 ± 0.0036 | 0.4689 ± 0.0019 | — |
|  | Raw genotype<br>(LR, elastic net) | 114,065 | — | 0.5304 ± 0.0309 | **0.5342** ± 0.0338 | — |
|  | predSEED RAVEN<br>(w/o MHCA) | 7,040<br>→ 215 | 16.2×<br>530.5× | 0.4883 ± 0.0492 | 0.4836 ± 0.0419 | 92.1% |
|  | predSEED RAVEN | 7,040<br>→ 184 | 16.2×<br>619.9× | 0.4874 ± 0.0242 | 0.4788 ± 0.0166 | 91.9% |
|  | SEED RAVEN | 7,040<br>→ 44 | 16.2×<br>2,592× | 0.4787 ± 0.0258 | 0.4309 ± 0.0270 | 90.3% |
|  | autoSEED RAVEN | 7,040<br>→ 8 | 16.2×<br>14,258× | **0.5409** ± 0.0284 | 0.3878 ± 0.0321 | **102.0**% |

## Footnotes

1 https://pytorch.org/

2 https://scikit-learn.org

